# ECBF-MCL: Explainable CNN-based Framework For Multi-Crop Leaf Disease Detection from Real-World Images

**DOI:** 10.64898/2026.12.14.774071

**Authors:** AL Imran, A. H. M. Osama Haque

## Abstract

Plant diseases pose a major threat to global agricultural productivity, yet accurate diagnosis in real-field environments remains challenging due to background clutter, illumination variability, and high visual similarity among plant species. This paper presents a robust deep learning framework for classifying multi-crop leaf species and diseases using real-world images. The proposed approach employs transfer learning with established convolutional neural network architectures and incorporates realistic data augmentation to improve generalization beyond laboratory-curated datasets. A comprehensive comparative evaluation demonstrates that ResNet50 consistently outperforms VGG16 and Inception, achieving an overall classification accuracy of 99.31% with uniformly high precision, recall, and F1-scores across all crop categories. Receiver operating characteristic analysis further confirms strong class separability and low false-negative rates, which are critical for practical agricultural decision-making. Model interpretability analysis using hierarchical activation maps and Grad-CAM reveals that the network focuses on biologically meaningful, disease and species-relevant leaf regions while suppressing background influence. These results indicate that residual learning significantly enhances robustness under real-world imaging conditions. Owing to its high accuracy, stable generalization, and interpretability, the proposed ResNet50-based framework is well-suited for deployment in mobile, IoT-enabled, and edge-computing systems for scalable precision agriculture.

## I. Introduction

Plant diseases remain one of the most significant threats to global agricultural productivity and food security. Pathogens and pests are estimated to cause approximately 20-40% of annual yield losses across major food crops worldwide, resulting in substantial economic damage and increased pressure on global food systems [1]. These impacts are particularly severe in developing and agriculture-dependent regions, where access to timely disease diagnosis and expert agronomic support is limited. With increasing global food demand, climate change, and evolving pathogen strains, the need for scalable, accurate, and field-deployable plant disease detection systems has become increasingly urgent.

Conventional plant disease diagnosis primarily relies on manual visual inspection performed by trained agronomists or plant pathologists. Although expert-based assessment can be effective, it is inherently labor-intensive, subjective, and difficult to scale, particularly in resource-constrained rural environments [2], [3]. Moreover, many plant diseases exhibit overlapping visual symptoms such as discoloration, necrosis, and leaf spot patterns, which complicates accurate differentiation even for experienced professionals. Diagnostic delays and misclassification often lead to inappropriate pesticide application, increased crop loss, and adverse environmental impacts.

Recent advances in artificial intelligence (AI), particularly convolutional neural network (CNN)-based deep learning, have demonstrated strong potential for automating plant disease detection using leaf images [2], [4], [5]. CNNs are well-suited for this task due to their ability to learn hierarchical spatial features directly from raw image data without handcrafted feature engineering. Numerous studies have reported high classification accuracy across a variety of crops, including rice, tomato, potato, and banana, using CNN-based architectures [6]–[8]. Well-established models such as VGG16, ResNet, and Inception have become widely adopted benchmarks for plant disease recognition [9], [10].

Despite these advances, a major limitation persists in the form of limited generalization to real-world agricultural environments. Many existing models are trained and evaluated on laboratory-curated datasets, such as PlantVillage, where images are captured under controlled lighting conditions with uniform backgrounds and isolated leaves [4], [11]. Although these datasets facilitate high benchmark accuracy, CNN models trained on them often suffer from significant performance degradation when deployed in real-field conditions, where images exhibit background clutter, variable illumination, occlusions, and heterogeneous disease severity [5], [12]. This domain shift remains a critical barrier to real-world adoption.

Recent research emphasizes the importance of realistic data augmentation, diverse multi-crop datasets, and robust CNN architectures to address these generalization challenges [4], [5], [12]. In particular, deeper CNN models with improved feature reuse and gradient flow, such as ResNet50, have demonstrated superior robustness across complex visual recognition tasks [9]. However, systematic evaluations of such architectures for multi-crop disease detection using real-world imagery remain limited.

Beyond algorithmic accuracy, there is increasing interest in deployment-oriented plant disease detection systems, including mobile applications, IoT-enabled monitoring platforms, and robotic or drone-based inspection frameworks [13], [14]. These applications require CNN models that balance accuracy, robustness, and computational efficiency, reinforcing the need for architectures that generalize well under practical constraints. Recent surveys consistently highlight that future progress in this domain depends not only on improved classification performance but also on dataset realism, cross-crop generalization, and field readiness [4], [5], [12].

Figure 1 illustrates the overall workflow of the proposed system, detailing the integration of real and augmented leaf images, preprocessing, transfer learning–based feature extraction, and classification. The framework further incorporates comprehensive performance evaluation and Grad-CAM based explainability to support reliable and interpretable deployment in real-world agricultural settings.

**Fig. 1:**
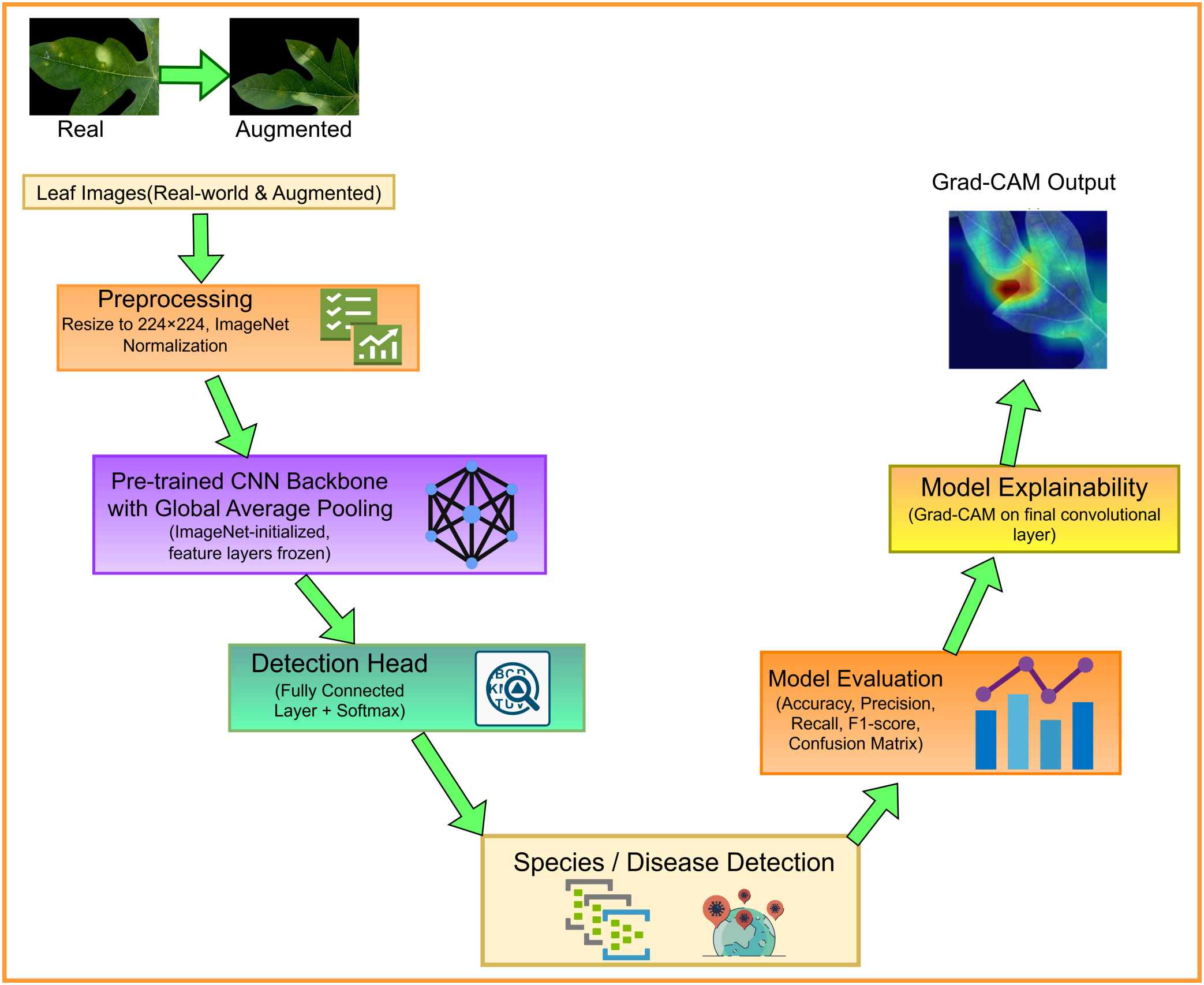
Overview of the proposed explainable CNN-based framework for plant leaf species and disease detection.

### A. Our Contributions

The main contributions of this study are summarized as follows:

- **CNN-Based Deep Learning Framework:** We propose a robust convolutional neural network (CNN)-based deep learning framework for multi-crop leaf disease detection using real-world and augmented image data, explicitly avoiding reliance on controlled laboratory assumptions.
- **Comparative Evaluation of Established CNN Architectures:** A systematic and fair comparison of widely adopted CNN architectures-VGG16, ResNet50, and Inception is conducted under identical training, validation, and testing protocols, ensuring transparent and reproducible performance assessment.
- **Enhanced Generalization Through Realistic Data Augmentation:** The framework incorporates advanced data augmentation strategies designed to simulate real agricultural environments, significantly improving model generalization and reducing performance degradation caused by domain shift.
- **Multi-Crop Applicability and Scalability:** The proposed approach is evaluated across multiple crop species, addressing the limitations of crop-specific models and enhancing scalability for deployment in heterogeneous agricultural settings.
- **Deployment-Oriented Design:** By emphasizing robustness and computational efficiency, the proposed CNN-based framework is suitable for integration into mobile applications, IoT-enabled monitoring systems, and edge-computing platforms used in precision agriculture.

## II. Literature Review

Automated plant disease detection has attracted significant research attention in recent years due to its potential to improve agricultural productivity, reduce crop losses, and support sustainable farming practices. This section reviews prior work on plant disease diagnosis, with a particular focus on CNN-based deep learning approaches, dataset limitations, and challenges related to real-world deployment.

### A. Traditional and Image-Based Plant Disease Diagnosis

Early approaches to plant disease diagnosis relied on manual visual inspection and classical image processing techniques, including color analysis, texture descriptors, edge detection, and morphological operations [3], [4]. While these methods enabled basic automation, their performance was highly sensitive to illumination changes, background complexity, and handcrafted feature selection. As a result, traditional image processing approaches struggled to generalize across different crops, disease types, and environmental conditions, limiting their practical applicability in real agricultural settings [5].

### B. CNN-Based Deep Learning for Plant Disease Detection

The introduction of convolutional neural networks (CNNs) marked a major advancement in automated plant disease detection. Ferentinos [2] demonstrated that CNN-based models significantly outperform classical machine learning techniques in multi-crop disease classification tasks. Subsequent studies adopted established CNN architectures such as VGG, Inception, and ResNet, achieving high classification accuracy across various crops including rice, tomato, potato, and banana [6]– [8].CNNs are particularly effective due to their ability to learn hierarchical representations directly from raw images, capturing both low-level visual patterns and high-level semantic features.

### C. Dataset Limitations and Generalization Challenges

Despite strong performance on benchmark datasets, many CNN-based plant disease detection models suffer from limited generalization to real-world agricultural environments. Widely used datasets, such as PlantVillage, consist primarily of laboratory-curated images captured under controlled lighting conditions with uniform backgrounds and isolated leaves [4], [11]. Models trained on such datasets often exhibit substantial performance degradation when applied to field images containing background clutter, illumination variability, occlusions, and diverse disease severity levels [5], [12].

Recent studies and surveys emphasize that dataset diversity and realism are critical factors influencing model robustness [4], [12]. Without exposure to realistic visual variability during training, CNN models remain vulnerable to domain shift, limiting their effectiveness in practical agricultural applications.

### D. Role of Data Augmentation and Multi-Crop Evaluation

To mitigate dataset bias and improve generalization, several studies have explored the use of data augmentation techniques, including geometric transformations, illumination variation, noise injection, and occlusion simulation [8]. Such strategies help CNN models learn invariant features and reduce overfitting to controlled imaging conditions.

In parallel, multi-crop evaluation has emerged as an important research direction. While many prior works focus on single-crop disease detection, multi-crop frameworks provide better scalability and reflect real agricultural scenarios more accurately [6], [12]. However, comprehensive evaluations of CNN architectures across multiple crops using realistic datasets remain limited.

### E. Deployment-Oriented CNN Models for Smart Agriculture

Beyond classification accuracy, practical deployment of plant disease detection systems requires models that balance robustness, efficiency, and scalability. Recent research has explored the integration of CNN-based models into mobile applications, IoT-enabled monitoring systems, and robotic platforms for real-time disease detection [13], [14]. These applications highlight the importance of selecting CNN architectures that perform reliably under computational constraints while maintaining robustness to environmental variability.

Surveys consistently indicate that future progress in this domain depends not only on algorithmic improvements but also on deployment readiness, dataset realism, and cross-crop generalization [4], [5], [12].

### F. Research Gaps and Motivation

Despite significant advancements in CNN-based plant disease detection, several critical research gaps persist: (i) limited robustness of existing models when applied under real-world field conditions, (ii) heavy dependence on laboratory-curated datasets that may not reflect practical variability, (iii) inadequate evaluation across multiple crop types using realistic field imagery, and (iv) a lack of performance analysis tailored to deployment scenarios. Addressing these gaps is essential to develop more reliable and generalizable models suitable for practical agricultural applications.

### G. Summary of Existing Studies

Table I presents a comparative analysis of representative plant disease detection studies, highlighting differences in methodology, crop scope, dataset characteristics, and key limitations. The comparison reveals that most existing approaches rely heavily on controlled or semi-controlled datasets and CNN-only architectures, which limits robustness under real-world conditions. Furthermore, many studies focus on single-crop scenarios and lack deployment-oriented evaluation, particularly for mobile, IoT, and edge-based applications. These observations further motivate the need for a robust, multi-crop, and deployment-ready framework, as proposed in this work.

**TABLE I:**
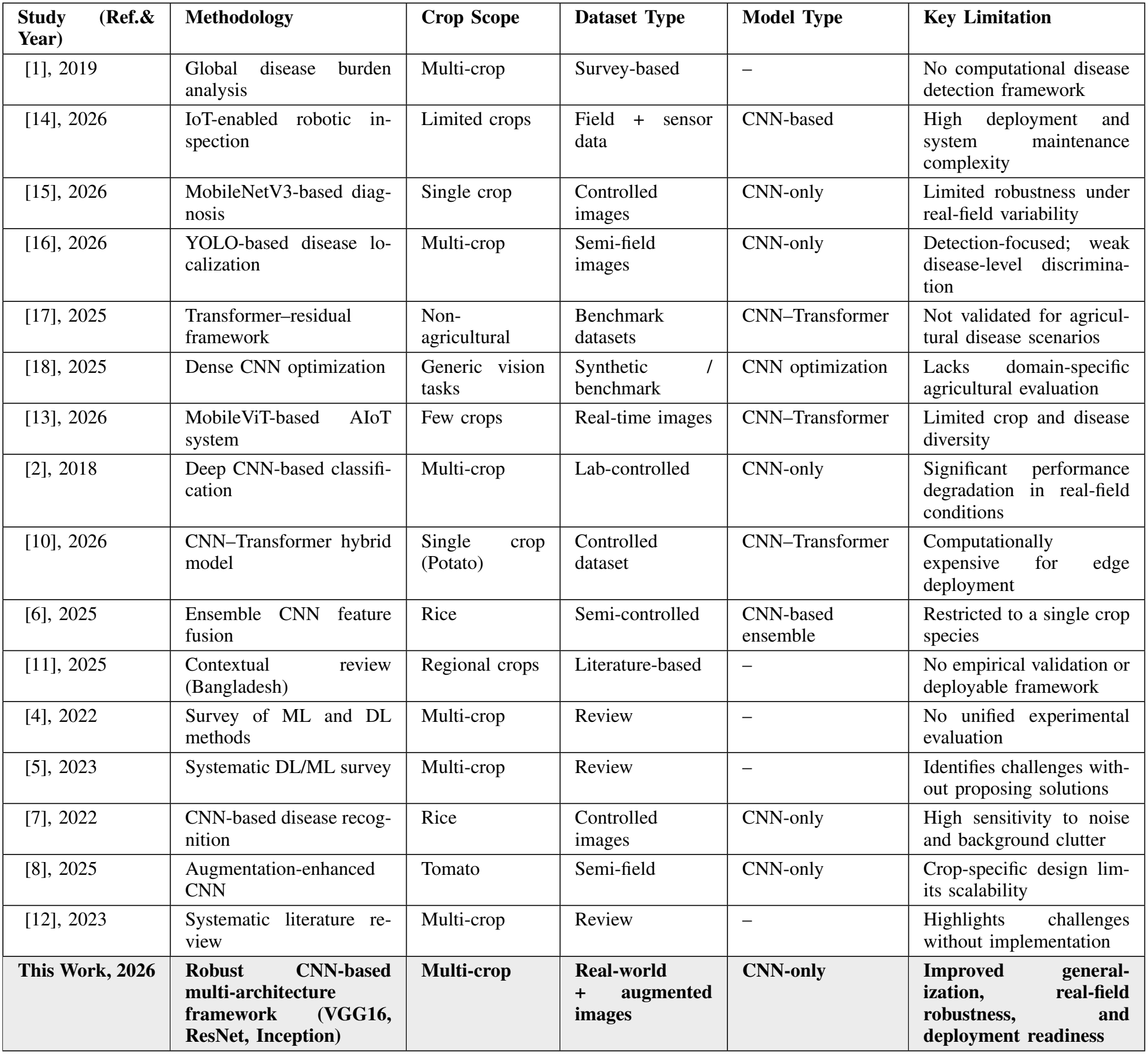
Critical Comparison of Representative Plant Disease Detection Studies.

| **Study (Ref.& Year)** | **Methodology** | **Crop Scope** | **Dataset Type** | **Model Type** | **Key Limitation** |
|---|---|---|---|---|---|
| [1], 2019 | Global disease burden analysis | Multi-crop | Survey-based | – | No computational disease detection framework |
| [14], 2026 | IoT-enabled robotic in-spection | Limited crops | Field + sensor data | CNN-based | High deployment and system maintenance complexity |
| [15], 2026 | MobileNetV3-based diag-nosis | Single crop | Controlled images | CNN-only | Limited robustness under real-field variability |
| [16], 2026 | YOLO-based disease lo-calization | Multi-crop | Semi-field images | CNN-only | Detection-focused; weak disease-level discrimina-tion |
| [17], 2025 | Transformer–residual framework | Non-agricultural | Benchmark datasets | CNN–Transformer | Not validated for agricul-tural disease scenarios |
| [18], 2025 | Dense CNN optimization | Generic vision tasks | Synthetic / benchmark | CNN optimization | Lacks domain-specific agricultural evaluation |
| [13], 2026 | MobileViT-based AIoT system | Few crops | Real-time images | CNN–Transformer | Limited crop and disease diversity |
| [2], 2018 | Deep CNN-based classifi-cation | Multi-crop | Lab-controlled | CNN-only | Significant performance degradation in real-field conditions |
| [10], 2026 | CNN–Transformer hybrid model | Single crop (Potato) | Controlled dataset | CNN–Transformer | Computationally expensive for edge deployment |
| [6], 2025 | Ensemble CNN feature fusion | Rice | Semi-controlled | CNN-based ensemble | Restricted to a single crop species |
| [11], 2025 | Contextual review (Bangladesh) | Regional crops | Literature-based | – | No empirical validation or deployable framework |
| [4], 2022 | Survey of ML and DL methods | Multi-crop | Review | – | No unified experimental evaluation |
| [5], 2023 | Systematic DL/ML survey | Multi-crop | Review | – | Identifies challenges with-out proposing solutions |
| [7], 2022 | CNN-based disease recog-nition | Rice | Controlled images | CNN-only | High sensitivity to noise and background clutter |
| [8], 2025 | Augmentation-enhanced CNN | Tomato | Semi-field | CNN-only | Crop-specific design lim-its scalability |
| [12], 2023 | Systematic literature re-view | Multi-crop | Review | – | Highlights challenges without implementation |
| **This Work, 2026** | **Robust CNN-based multi-architecture framework (VGG16, ResNet, Inception)** | **Multi-crop** | **Real-world + augmented images** | **CNN-only** | **Improved general-ization, real-field robustness, and deployment readiness** |

## III. Methodology

### A. Data Preparation and Preprocessing

We developed the plant classification system using a dual-dataset approach to enhance model robustness and generalization capability. Two distinct image collections were utilized: a “Background Removed” dataset containing images with clean backgrounds to reduce noise and focus on plant features, and an “Image Augmentation” dataset. These provide additional variations to prevent overfitting.

All images are processed according to ImageNet pre-trained model requirements. Input images were resized to 224×224 pixels and converted to tensor format. Normalization was applied using ImageNet statistics (mean = [0.485, 0.456, 0.406], std = [0.229, 0.224, 0.225]) to ensure compatibility with the pre-trained VGG16 weights and maintain optimal feature extraction performance. We did 80-20 train-test split to ensure unbiased evaluation. Data loaders were configured with a batch size of 32 with training data and parallel processing (num_workers=2) with memory pinning for efficient GPU utilization.

### B. Model Architecture

#### 1) Transfer Learning Approach

The classification system employed VGG16 architecture pre-trained on ImageNet as the backbone network. This choice was motivated by VGG16’s proven effectiveness in image feature extraction and its relatively straightforward architecture that facilitates interpretability analysis.

#### 2) Architecture Design

To adapt the pre-trained VGG16 for plant classification, a selective fine-tuning strategy was implemented. Details are as follows:

- All convolutional layers in the feature extraction component were frozen to preserve learned ImageNet features. The final classification layer was modified and made trainable.
- The original 1000-class output layer was replaced with a custom linear layer matching the number of plant species in the dataset.
- As loss function we used Cross-entropy loss

#### 3) Training Configuration

For training, we used the following setup:

- Epochs: 10
- Batch Size: 32
- Hardware: GPU acceleration with CUDA support
- Optimizer: Adam (learning rate = 0.001)
- Memory optimization: Pin memory enabled for efficient CPU-GPU data transfer

### C. Model Interpretability and Explainability

To understand and interpret the predictions made by the model, multi-layer activation analysis was implemented as the primary explainability method.

- We chose the features extracted from convolutional layers of different depths (Conv3_3, Conv4_3, Conv5_3)
- Activation maps were generated and overlaid on original images to highlight regions of model attention
- Global average pooling was applied to channel-wise activations, followed by normalization for clear visualization.

## IV. Results

In order to ensure fare evaluation, several CNN architectures are applied, such as VGG16, ResNet50 and Inception. Although VGG16 was proposed as a control model and a more thorough analysis of the model based on the activation levels, ResNet50 delivered better classification and stable results in all quantitative evaluations. Therefore, we focused on the detailed performance generated by ResNet50 architecture including accuracy and loss curves, ROC analysis and confusion matrix.

### A. Training and Convergence

The ResNet50 model showed stable and efficient convergence in the course of training. Figure 2 denotes the training accuracy and loss curves and training with 10-epoch training period. The training loss kept on reducing gradually as it was around 0.40, then reduced to 0.30, which is a good indicator of the optimization of the training and the feature extraction. Minor variations found in later epochs were insignificant and they did not point to overfitting.

**Fig. 2:**
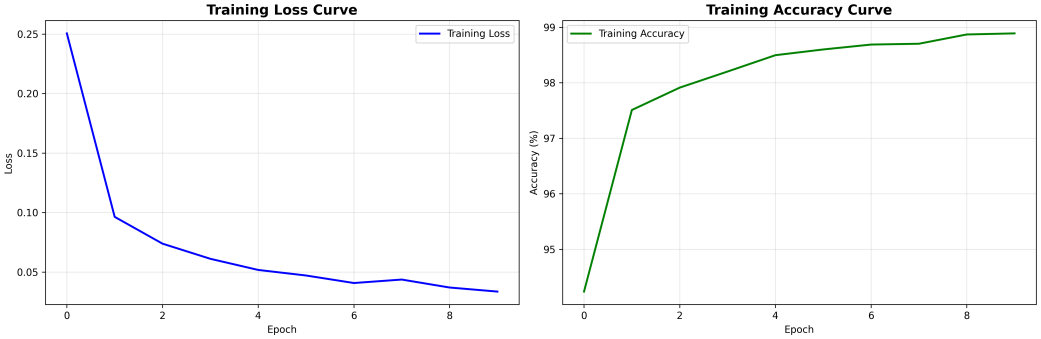
Training and Loss curve.

The accuracy of training improved steadily, starting at 90.5% in the initial epoch up to more than 98% in further epochs. This indicates a fast adaptation of the pre-trained ResNet50 backbone to the target domain.

### B. Classification Performance

ResNet50 model had an overall test accuracy of 99.31% which shows good generalization ability to unseen real-world leaf images. Table II shows detailed performance measures. All the four plant species demonstrated good precision, recall, and F1-scores, so the balanced measurement without bias in favor of a particular class was observed. Interestingly, Papaya and Hibiscus showed almost perfect recall (0.9971 and 0.9982 respectively). This proves high adaptability of the model to identify properly disease and species-specific patterns despite having background clutter and changes in illumination.

**TABLE II:**
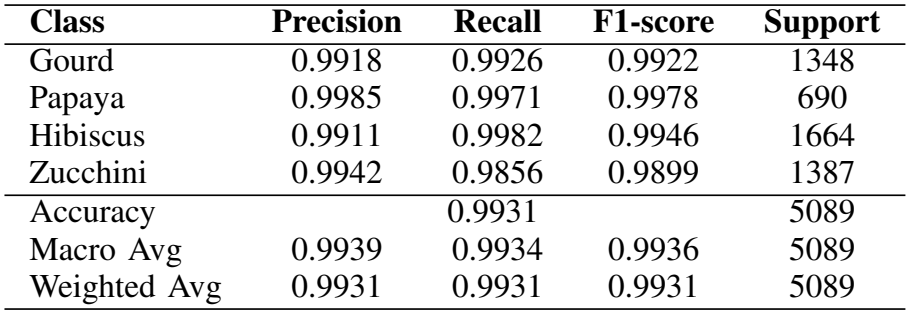
Classification Report.

### C. ROC Curve

Figure 3 shows the Receiver Operating Characteristic (ROC) curves of all classes. The curves are very separated against the diagonal base and this makes sure that there is high discriminatory power amongst the plant categories. The high area under ROC curves are the result of high sensitivity and specificity. This is a significant characteristic in agricultural decision-making in the real world, where false negatives may result in a delayed response.

**Fig. 3:**
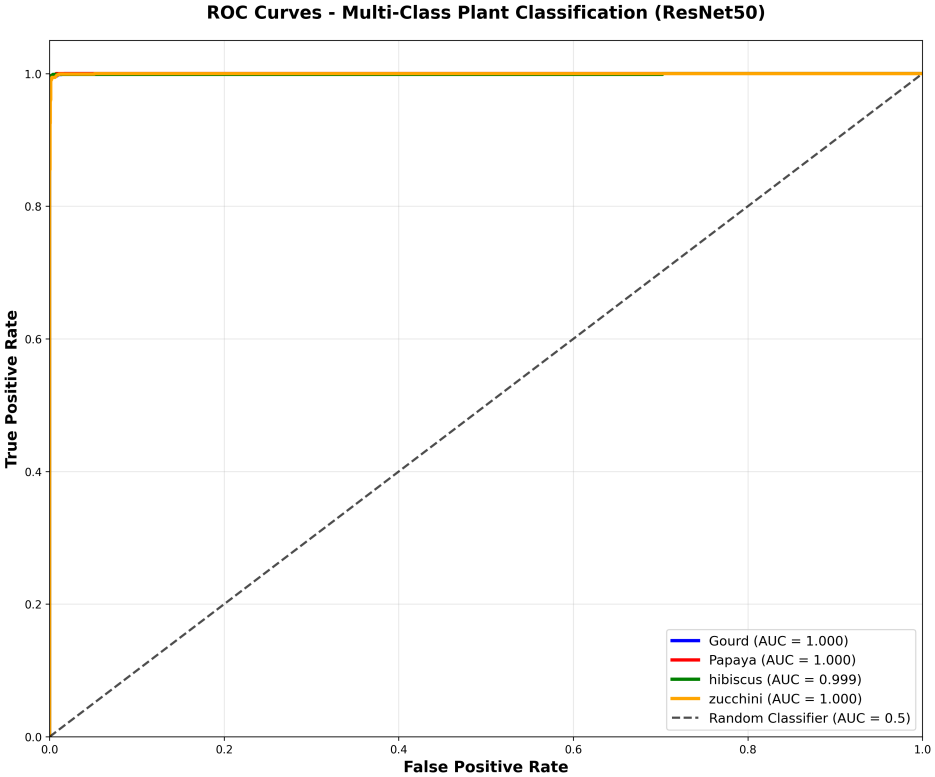
ROC curve.

### D. Confusion Matrix

Figure 4 provides a detailed information about the behavior of the class-wise prediction through the confusion matrix. The model shows little misclassification by species.

**Fig. 4:**
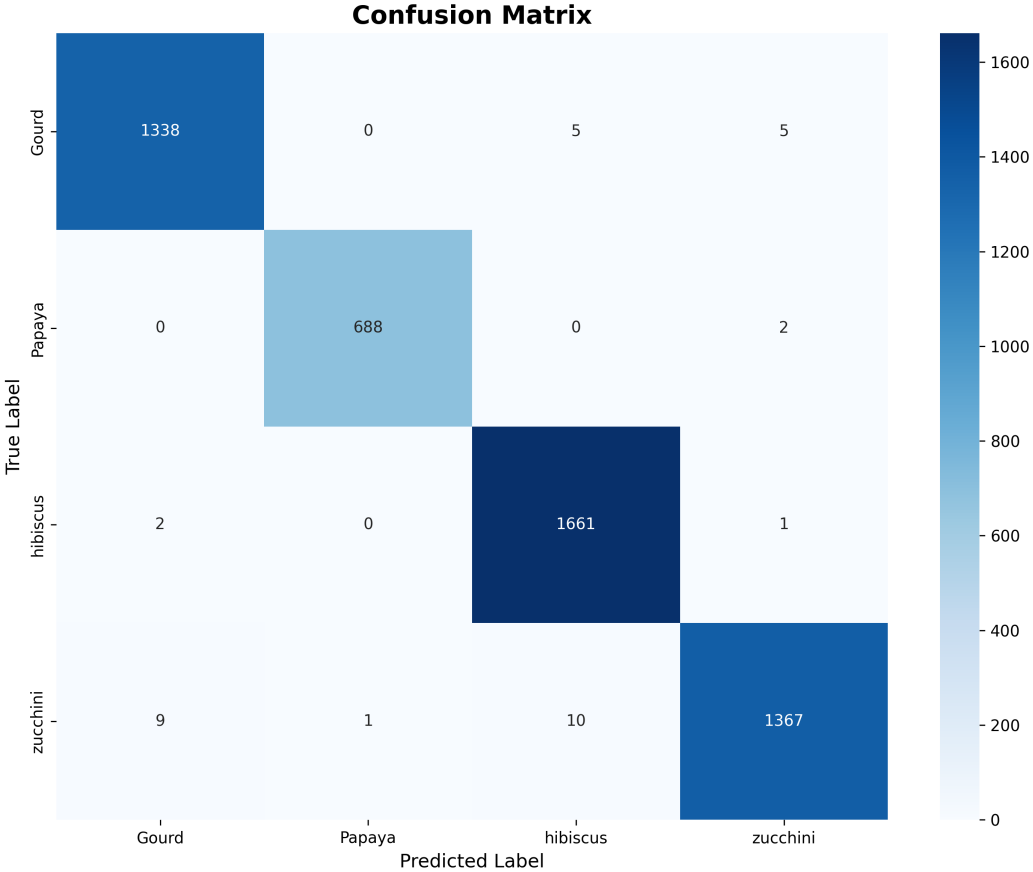
Confusion Matrix.

### E. Hierarchical Activation Analysis Using VGG16

In order to investigate the acquisition of feature learning in various convolutional depths qualitatively, layer-wise activation maps were extracted in the VGG16 model. This helps us derive an easier and more interpretable architecture to visualize. Figure 5 shows typical activation responses to a Gourd leaf image at increasing network depth.

**Fig. 5:**
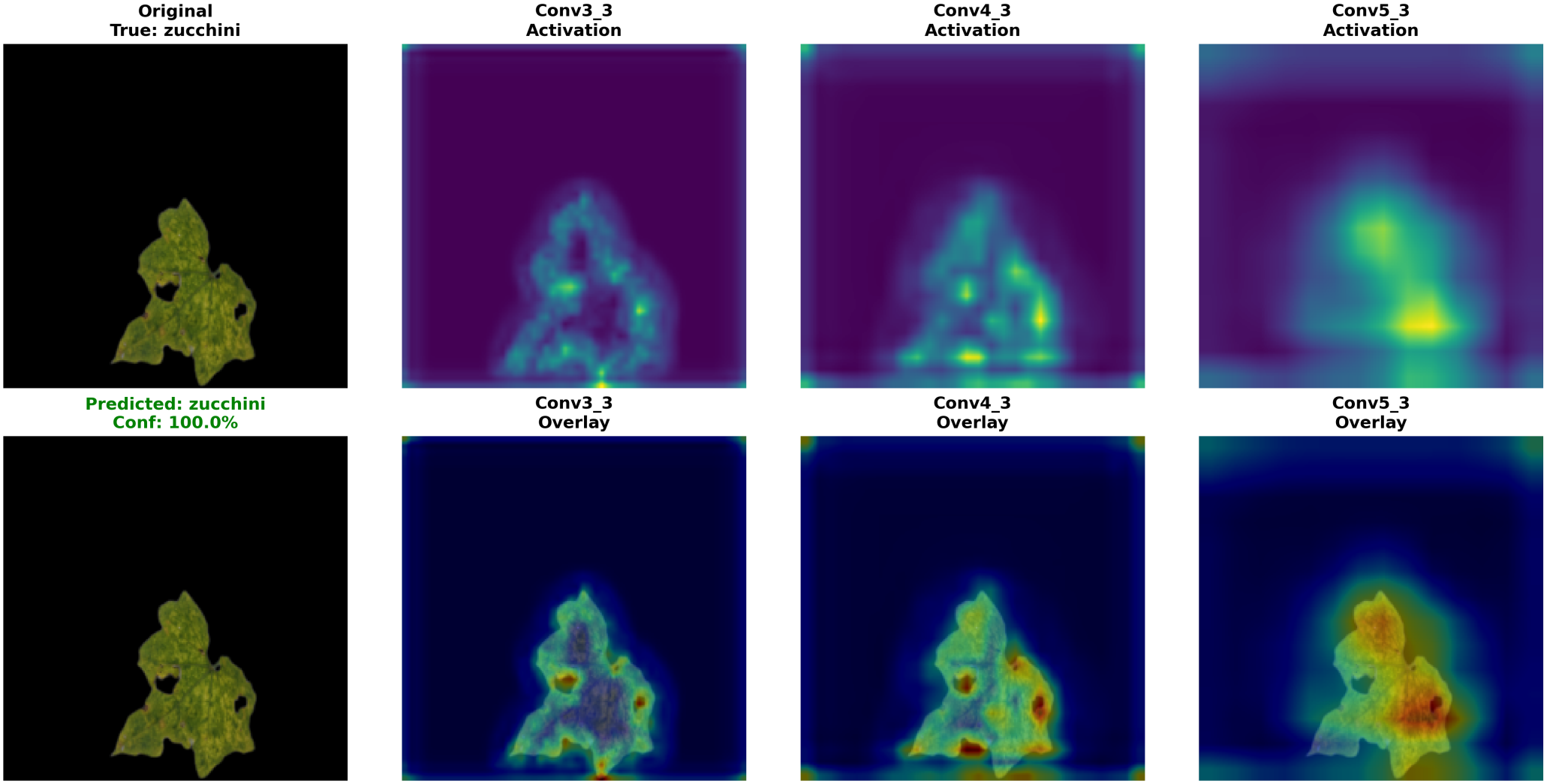
Activation Heatmap.

- Conv3_3 Layer (Early):
  - Captures low-level features including edges, textures and basic shape information.
  - Shows distributed activation patterns across the entire plant structure. This includes leaf boundaries and surface textures.
- Conv4_3 Layer (Mid-Level):
  - Exhibits more focused activation on distinctive plant regions. These regions are more structured.
  - Begins to distinguish between plant components.
- Conv5_3 Layer (High-Level):
  - Reveals highly concentrated activation on the most discriminative plant regions.
  - Shows selective attention to species-specific patterns and exhibits the most focused and interpretable activation patterns.

### F. Grad-CAM Interpretability Analysis (ResNet50)

To supplement the analysis based on activation and have interpretability on the decision level, Grad-CAM visualization was implemented on the ResNet50 model, as depicted in Figure 6. In the figure, we checked an iamge of Papaya varient along with its Grad-CAM overlay and activation heatmap. In comparison to raw activation maps, Grad-CAM identifies areas that directly affect the final classification decision.

**Fig. 6:**
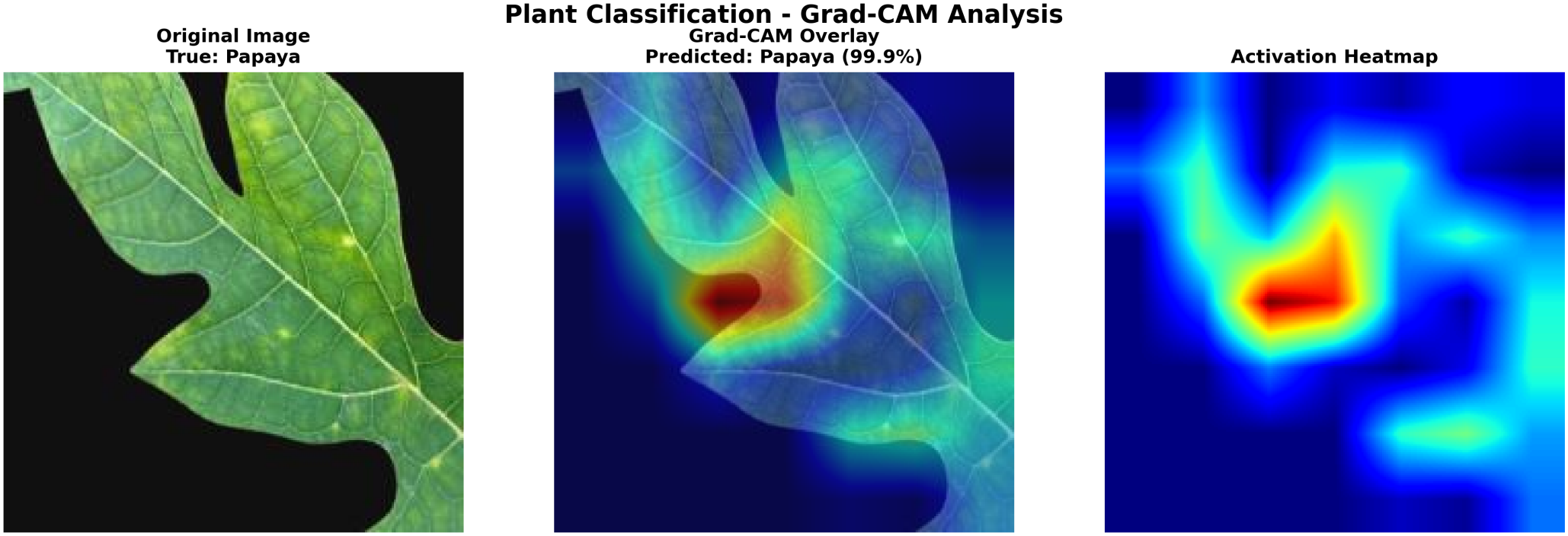
Grad-Cam Interpretability.

The outputs of the Grad-CAM indicate that the ResNet50 model has been shown to focus on disease-related and species-specific areas of the leaf, including lesion borders, discolouration areas, and veins, and avoid unimportant background features.

Notably, Grad-CAM visualizations are also independent of a variety of background scenarios and changes of illumination, which proves the strength of the model and contributes to its applicability in the real world. High quantitative performance and interpretable patterns of attention increase the confidence in the proposed system in the precise application of agriculture.

## V. Future Work

- **Disease Severity and Progression Analysis:** Future work will extend the proposed framework to estimate disease severity levels and analyze disease progression over time, enabling early risk assessment and timely intervention.
- **Expanded and Diverse Real-World Datasets:** The framework will be evaluated on larger and more diverse datasets collected under varying environmental conditions, including different illumination, background complexity, crop growth stages, and geographic regions, to further enhance generalization.
- **Lightweight and Edge-Optimized Models:** Model compression techniques such as pruning, quantization, and knowledge distillation will be explored to reduce computational and memory overhead, facilitating real-time deployment on mobile devices, drones, and edge-based IoT platforms.
- **Cross-Domain and Cross-Crop Generalization:** Future studies will investigate domain adaptation and transfer learning strategies to ensure consistent performance across unseen farms, imaging devices, and crop varieties.
- **Multi-Modal Data Integration:** Incorporating additional modalities such as environmental sensor data (e.g., temperature, humidity, and soil conditions) and spectral or hyperspectral imagery will be explored to improve disease discrimination and decision reliability.
- **Enhanced Explainability and User Trust:** Further development of explainable AI techniques will be pursued to provide clearer visual and quantitative explanations, supporting user trust and practical adoption by farmers and agronomists.

## VI. Conclusion

This study demonstrates that robust and generalizable plant disease classification from real-world images is achievable when deep learning models are designed and evaluated beyond laboratory-controlled assumptions. By systematically comparing established convolutional neural network architectures and incorporating realistic data augmentation, we show that residual learning plays a critical role in capturing discriminative, biologically meaningful visual patterns under diverse field conditions. In particular, the ResNet50-based model consistently delivers near-perfect performance, achieving an overall accuracy of 99.31% while maintaining balanced precision and recall across multiple crop species.The results highlight that performance gains are not solely driven by increased model capacity, but by architectural properties that support stable optimization and effective feature reuse in visually complex environments. The strong class separability observed in receiver operating characteristic analysis, together with minimal confusion between species, underscores the model’s reliability in scenarios where false negatives can have substantial agricultural consequences.Equally important, interpretability analyses reveal that the model’s predictions are guided by disease- and species-relevant leaf regions rather than spurious background cues. This alignment between learned representations and biological characteristics enhances transparency and supports the practical deployment of deep learning systems in agriculture, where user trust and explainability are essential for adoption.Taken together, this work advances the development of deployable and explainable artificial intelligence for precision agriculture. By demonstrating high accuracy, robustness to real-world variability, and interpretable decision-making within a single framework, the proposed approach provides a scalable foundation for next-generation plant health monitoring systems. These findings contribute to bridging the gap between experimental deep learning research and reliable field-level agricultural applications, supporting more timely, data-driven disease management and sustainable crop production.

